# The use of Magnetic Resonance for Magnetic Field Timecourse Recording at sub-TR resolution: MR-MFTR

**DOI:** 10.64898/2026.12.26.776889

**Authors:** Ryan J. Larsen, Samar Wagih ElSayed, Bradley P. Sutton, Sepideh Sadaghiani

**Affiliations:** Department of Psychology, University of Illinois Urbana-Champaign; Beckman Institute for Advanced Science and Technology, University of Illinois Urbana-Champaign; Department of Bioengineering, University of Illinois Urbana-Champaign

**Keywords:** Magnetic Field Timecourse Recording (MR-MFTR), Neural magnetic fields (NMFs), Sub-repetition time (sub-TR) sampling, Magnetic field waveform measurement

## Abstract

**Purpose:** To describe a magnetic resonance (MR)-based method, termed MR-Magnetic Field Timecourse Recording (MR-MFTR), for measuring magnetic field timecourses at temporal resolutions finer than the repetition time (TR), without requiring synchronization between the magnetic field timecourse and the MR acquisition.

**Theory and Methods:** MR-MFTR samples multiple time points during an MR echo or free induction decay (FID), distinguishing slowly varying magnetic fields from more rapidly varying fields. Slowly varying fields, such as those induced by respiration, produce approximately linear phase evolution during individual acquisitions, whereas rapidly varying fields produce nonlinear phase changes. MR-MFTR removes the linear phase component and uses the residual nonlinear phase information from acquisitions with different temporal offsets to reconstruct magnetic field timecourses through an inverse problem.

**Results:** The method was demonstrated by measuring magnetic field waveforms with a period of 100 ms and amplitudes below 1 nT, generated in the human brain by an external solenoid. The reconstructed waveforms demonstrated the ability of MR-MFTR to recover weak, time-varying magnetic fields with high signal-to-noise ratio.

**Conclusion:** MR-MFTR enables magnetic field timecourse reconstruction at temporal resolutions finer than TR without requiring synchronization with the underlying waveform. The method provides a promising framework for future measurements of sub-nanotesla neuronal magnetic fields within the human brain.

## Introduction

Measurements of magnetic field timecourses (MFTs) have broad utility across biological and nonbiological domains. In nonbiological settings, they can be used to characterize phenomena such as eddy currents and temperature-dependent magnetic field variations (1,2). In biology, MFTs arise from electrical activity in skeletal muscle, the heart, and the nervous system (3). In the brain, temporal dynamics are particularly important because neuronal computations occur on millisecond time scales and are expressed through event-related potentials (ERPs), event-related fields (ERFs), and oscillatory activity (4–19). Differences in the timing and amplitude of these signals are associated with variations in cognition, neurological disease, and mental health (8–10,13–16).

Several noninvasive techniques are available for measuring these signals, including electromyography, electrocardiography, electroencephalography, magnetomyography, magnetocardiography, and magnetoencephalography. Electrical methods suffer from limited spatial localization because electric fields spread through conductive tissue. Magnetic methods are less affected by tissue conductivity but are constrained by substantial spatial attenuation of magnetic fields with distance from their source. Although biological magnetic fields are on the order of nanotesla near their sources (20,21), they typically decrease to pico- or femtotesla levels at sensors outside the body (3,22). This attenuation motivates methods capable of measuring MFTs directly within localized tissue regions.

Magnetic resonance (MR) methods are well suited to this challenge because they provide excellent spatial localization, permit measurements within tissue, and sample signals at rates of approximately 5 kHz. Unlike external magnetometers, where spin sensitivity is confined to the sensor (23), MRI uses spins within the tissue itself, enabling magnetic field measurements near the source. Previous MR studies (24–59) have attempted to detect neuronal magnetic fields (NMFs) in both grey (35,41,57) and white matter (29,33,34,44). However, most approaches obtain a single measurement per repetition time (TR), thereby reducing the rich temporal information present within the echo or free induction decay (FID) to a temporally averaged signal (24–59).

Previous efforts have largely focused on detecting small MR signal changes associated with neuronal activity. In the present work, we pursue a complementary goal: reconstruction of the magnetic field timecourse itself. A recovered waveform could be compared with independent electrophysiological measurements and expected neurophysiological responses, potentially providing a more stringent test of neuronal origin than signal detection alone. Because brain function depends on rapidly evolving neural dynamics, resolving temporal structure is important for understanding both normal and altered neural activity.

Achieving temporal resolution finer than TR requires exploiting MR data sampled during the echo or FID, rather than reducing each acquisition to a single measurement (2,49). Changes in the magnetic field component parallel to the main magnetic field (B₀) alter MR phase evolution (Figure 1a). We use the term Magnetic Resonance–Magnetic Field Timecourse Recording (MR-MFTR) for methods that exploit this relationship to reconstruct MFTs. MR-MFTR can be implemented in single voxels, as in the present study, or extended to imaging, analogous to the relationship between magnetic resonance spectroscopy (MRS) and spectroscopic imaging (MRSI) (60)

**FIG. 1.**
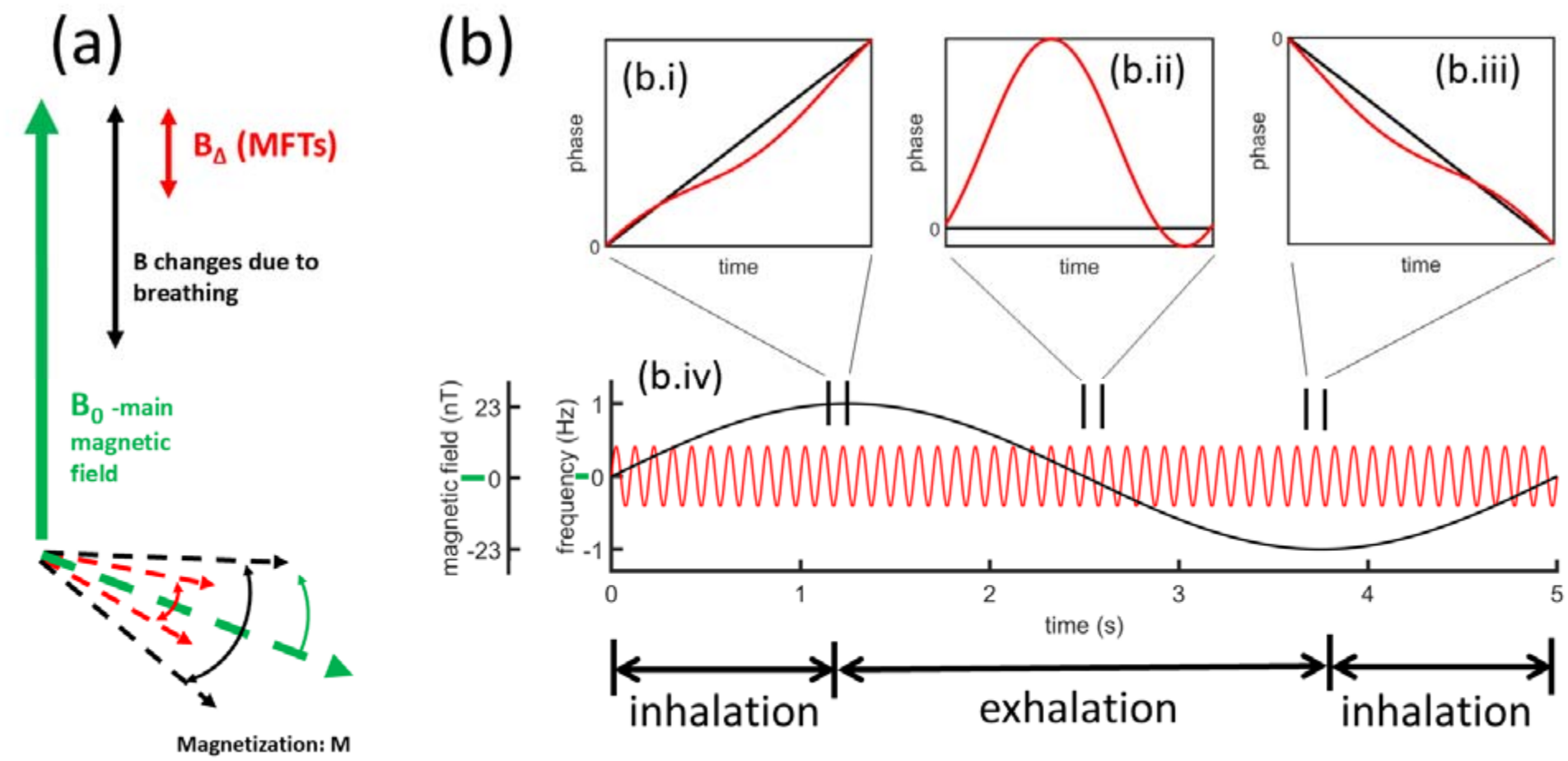
Schematic of MR-Magnetic Field Timecourse Recording (MR-MFTR) in the presence of breathing. This technique measures average magnetic field timecourses (MFTs) that occur over sub-TR timescales. (a) The MFTs are of amplitude B_Δ_, typically less than 1 nT, and illustrated by red solid bi-directional arrow) parallel to the primary field of the scanner, B_0_ (green solid arrow). The measurement of the MFTs is complicated by slow variations in local magnetic field e.g. those due to breathing-induced susceptibility effects (black solid bi-directional arrow). In the absence of magnetic field, the magnetization vector (green dashed arrow) precesses at the reference Larmor frequency. Variations in the rate of precession due to MFTs and breathing are shown by red dashed and black dashed arrows, respectively. (b) In this example, we facilitate visualization by showing a MFT signal that is a sinusoidal oscillation of period 100 ms and amplitude 10 nT, (whereas the signal detectable by the method might be much smaller or non-sinusoidal), which corresponds to a ^1^H frequency oscillation of amplitude 0.4 Hz, shown by red line in (b.iv). Frequency oscillations due to breathing are represented schematically by a sinusoidal oscillation of period 5 s and an amplitude of 23 nT or 1 Hz, shown by the black line in (b.iv). During the measurement of a FID or echo, the spectrometer records the temporal evolution of the phase angle relative to the receiver reference frequency, assigned to be zero (green horizontal lines) in (b.iv). During the ∼100 ms of signal acquisition from the FID or echo the change in phase angle due to breathing is approximately linear with respect to time, as shown by the solid black lines for (a) positive (≈+1 Hz), (b) zero, and (c) negative (≈-1 Hz) frequency portions corresponding to the top of inhalation, the midpoint of exhalation and the endpoint of exhalation of the breathing cycle. The red lines in the FID or echo measurements show phase changes produced by the MFTs over acquisition windows of 100 ms. Each acquisition begins at a different time within the period of the oscillatory MFT. MR-MFTR involves the removal of linear phase changes due to breathing, followed by the compilation of the oscillatory signals to recover the average magnetic field timecourse, or waveform.

One existing MR-MFTRI method is Submillisecond Periodic Event Encoded Dynamic Imaging (SPEEDI) (2), which achieves high temporal resolution by synchronizing acquisitions with a periodic event. This is well suited to time-locked responses but is less suited to spontaneous or nonstationary activity, for which the timing cannot be controlled by an external stimulus. Reconstructing such MFTs calls for acquisitions distributed across different portions of the waveform rather than repeatedly sampling a fixed temporal relationship to an event.

Here we present an MR-MFTR acquisition and reconstruction framework that does not require synchronization between the MR acquisition and the MFT. Acquisitions sample different portions of the MFT, and phase data are grouped according to their known timing relative to the waveform. Cumulative phase waveforms are then constructed and used to recover underlying MFTs. Thus, MR-MFTR provides measurements of both the amplitude and temporal structure of magnetic field fluctuations, rather than simply detecting their presence.

Physiological and instrumental field fluctuations can confound these measurements. Our processing separates approximately linear phase evolution within each acquisition, associated with slowly varying field disturbances, from residual nonlinear phase changes associated with more rapidly varying fields (Figure 1b).

To evaluate the approach under realistic physiological conditions, we used the human brain as a measurement environment, effectively a human brain “phantom” (30), rather than relying solely on nonbiological phantoms as in much prior work (27,38,41,52,54,56).

We develop the theory of MR-MFTR and validate the reconstruction method using oscillating magnetic fields generated by an external solenoid. Measurements in human white and grey matter demonstrate high signal-to-noise reconstruction of sub-nanotesla magnetic field waveforms. These experiments establish the feasibility of temporal reconstruction under physiological measurement conditions, while direct measurement of endogenous neuronal magnetic fields remains a goal for future work.

## Theory

Our theory applies to the measurement of any MFT, including both evoked and intrinsic signals and both periodic and nonperiodic timecourses. The method assumes that (1) the timing of each MR acquisition relative to the MFT is known and (2) acquisitions collectively sample the full range of phases of the MFT. For evoked responses, whether periodic or nonperiodic, the timing is provided directly by the stimulus. For spontaneous neuronal oscillations, timing information could be obtained from an independent electrophysiological measurement, such as EEG or MEG, allowing the phase of the MFT to be determined for each acquisition.

The requirement that acquisitions sample the full range of MFT phases is readily satisfied in practice. For responses evoked by periodic stimuli, such as flickering checkerboards, this condition can be achieved when the MR acquisition interval is not commensurate with the stimulus period, ensuring that acquisitions sample different phases of the MFT and ultimately cover the full phase range. For MFTs exhibiting variable frequency or intermittent phase resetting, including spontaneous neuronal oscillations, the fixed acquisition rate of most MR pulse sequences naturally leads to sampling across a broad range of phases. Consequently, MR-MFTR does not require a fixed oscillation frequency or the absence of phase resets. This flexibility is an important advantage of the method. In contrast, approaches such as SPEEDI (2), which rely on synchronization to a fixed oscillatory period, are less well suited for the measurement of spontaneous and nonstationary neuronal oscillations.

Consider a magnetization vector that is subjected to a repeating MFT, of duration *T_MF_* and a vector component *B*_Δ_, parallel to the primary scanner field, *B*_0_. An RF pulse is used to tip the magnetization vector into the transverse plane in a series of *N_av_* acquisitions, spaced with a repetition time of TR. TR is chosen such that the onset of the acquisitions (*t* = 0, where *t* denotes the time during each acquisition) are approximately evenly distributed across different portions of the period of the MFT. For each acquisition the in-plane phase angle *φ*(*t* = 0) = 0. The evolution of the phase angle, *φ_j_* over acquisition *j* of *N_av_* is determined by *B*_Δ_ according to

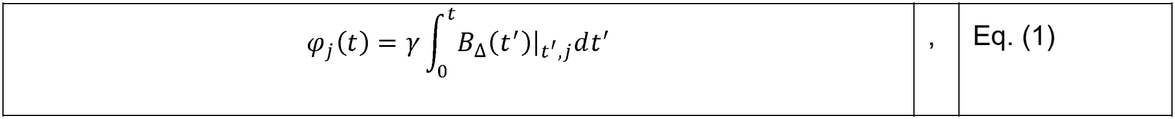

where *γ* denotes the gyromagnetic ratio and *B*_Δ_(*t*)|*_t_*_,*j*_ denotes the magnetic field at time *t* of the *j*^th^ acquisition. The phase angles sampled at a rate of Δ*t* in the MR experiment can be calculated using a discretized form of Eq. (1), which is

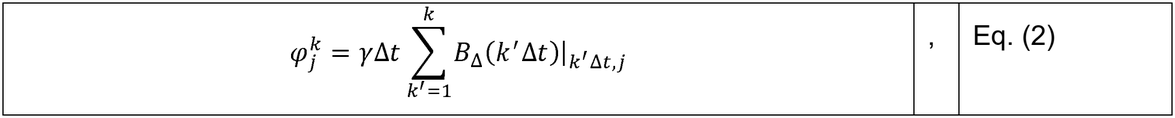

where 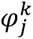 is the *k*^th^ point of the echo in the *j*^th^ acquisition, and *B*_Δ_(*k*^′^Δ*t*)|*_k_*_′Δ*t*,*j*_ denotes the magnetic field at the time *t* = *k*^′^Δ*t* within the echo of the *j*^th^ acquisition.

In experiments, measurements of 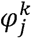 values are subjected to spurious variability due to the slow variations in the primary magnetic field, *B*_0_, of the scanner caused by scanner drift, breathing, and movement. We assume that the time scale of these magnetic field changes is slow relative to the MFTs that we seek to measure. We therefore correct for these effects by performing a linear fit to 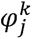 values calculated for each acquisition, *j*, over the points in the echo for which *k*Δ*t* < *t_fit_*. The fit is then subtracted from 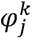 to produce corrected values of 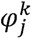.

These values are then binned into *N_bins_* equally space partitions of the MFT, based on the portion of the MFT unfolding during the acquisition of each data point. All phase values 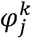 within each bin are then summed to produce a cumulative phase waveform, denoted ∑*φ*. Thus, each magnetic field waveform, *B*_Δ_, produces a characteristic cumulative phase waveform ∑*φ*. The shape, magnitude, and phase of ∑*φ* depends on the duration of the acquisition, denoted by *t_max_*, as shown in Figure 2.

**FIG. 2.**
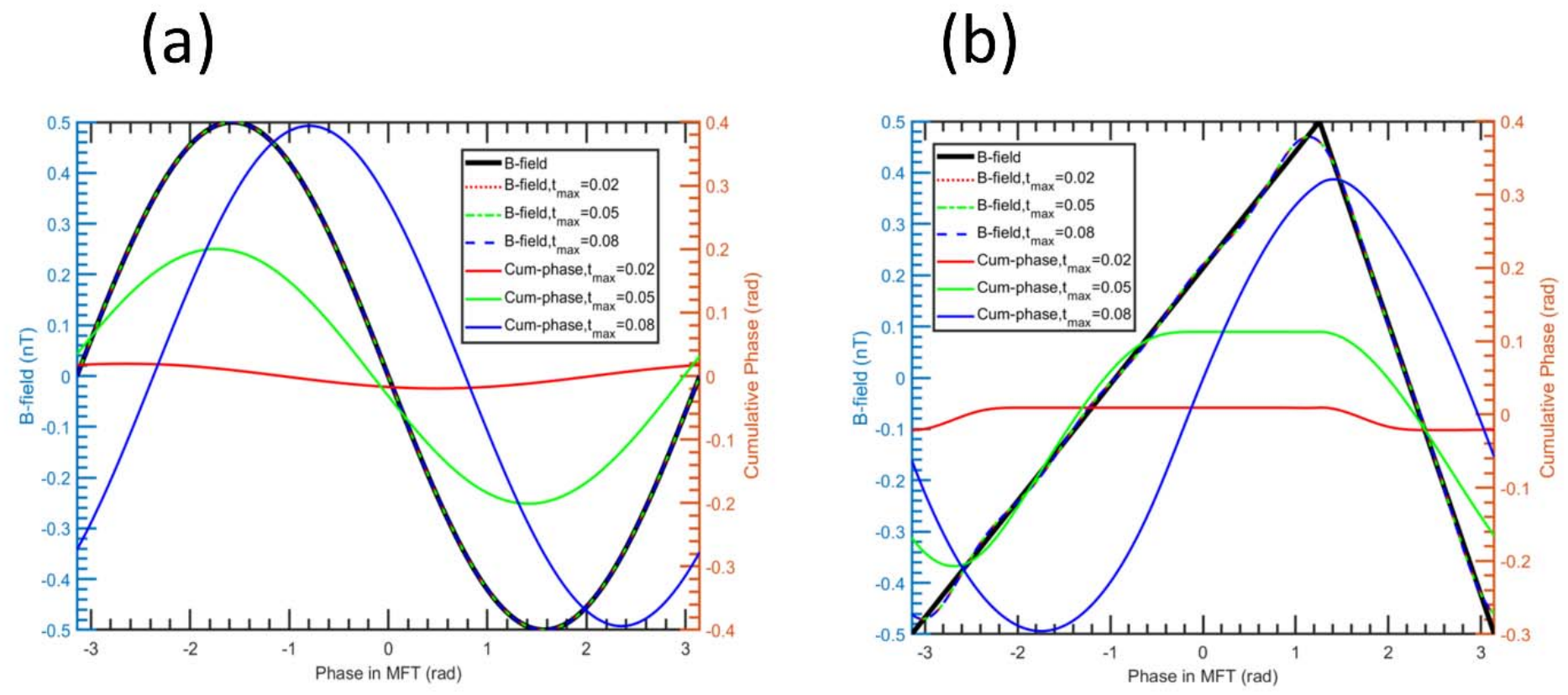
Two magnetic field timecourses (MFTs), or waveforms, *B*_Δ_ (black solid lines) and their associated cumulative phase waveforms, ∑*φ* (colored solid lines), for *t_max_* = 0.02 s (red), 0.05 s (green), and 0.08 s (blue). The *B*_Δ_ waveforms have amplitudes of 0.5 nT and are (a) a sine wave, and (b) an asymmetrical sawtooth function. The waveform periods are *T_MF_*=0.1 s, which corresponds to a frequency of 10 Hz. The *B*_Δ_ waveforms are used to generate ∑*φ* waveforms by calculating 500 phase angle acquisitions, or trajectories. The phase angle acquisitions are calculated using Eq. (2) with an increment of Δ*t* =0.2 ms, which corresponds to a 5 kHz sampling rate. Each of the 500 phase acquisitions begins (*t* = 0) at one of the 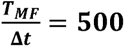 distinct time points within the magnetic field waveform. Calculated phase values 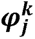 are then binned and summed at each time point of the magnetic field waveform, with *N_bins_*= 500. Approximations of *B*_Δ_, parametrized using Eq. (3) with *N*_B_=5, are calculated from each ∑*φ* using the “lsqnonlin” function of Matlab. These solutions exhibit good consistency with the original MFT (*t_max_* = 0.02 s (red dotted line), 0.05 s (green dash-dotted line), and 0.08 s (blue dashed line)).

In our method, the cumulative phase waveform Σ*φ* is measured experimentally, and then used to calculate the corresponding MFT, or waveform, *B*_Δ_. To do this, we parametrize *B*_Δ_ using Fourier coefficients according to

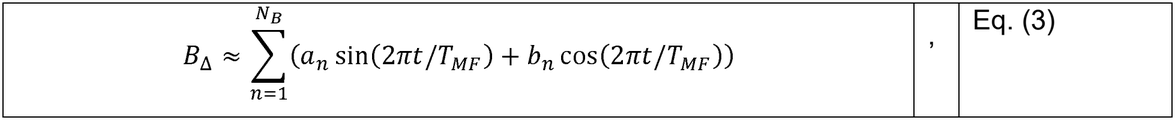

and then solve for the coefficients *a*_n_ and *b*_n_ simultaneously using least-squares data fitting, implemented by the MATLAB function “lsqnonlin”. These solutions show excellent agreement with the original function *B*_Δ_ for both sinusoidal and non-sinusoidal cases, as shown in Figure 2. The forward calculation from *B*_Δ_ to Σ*φ_j_*, and the inverse calculation from Σ*φ_j_* to *B*_Δ_ are summarized schematically in Figure 3.

**FIG. 3.**
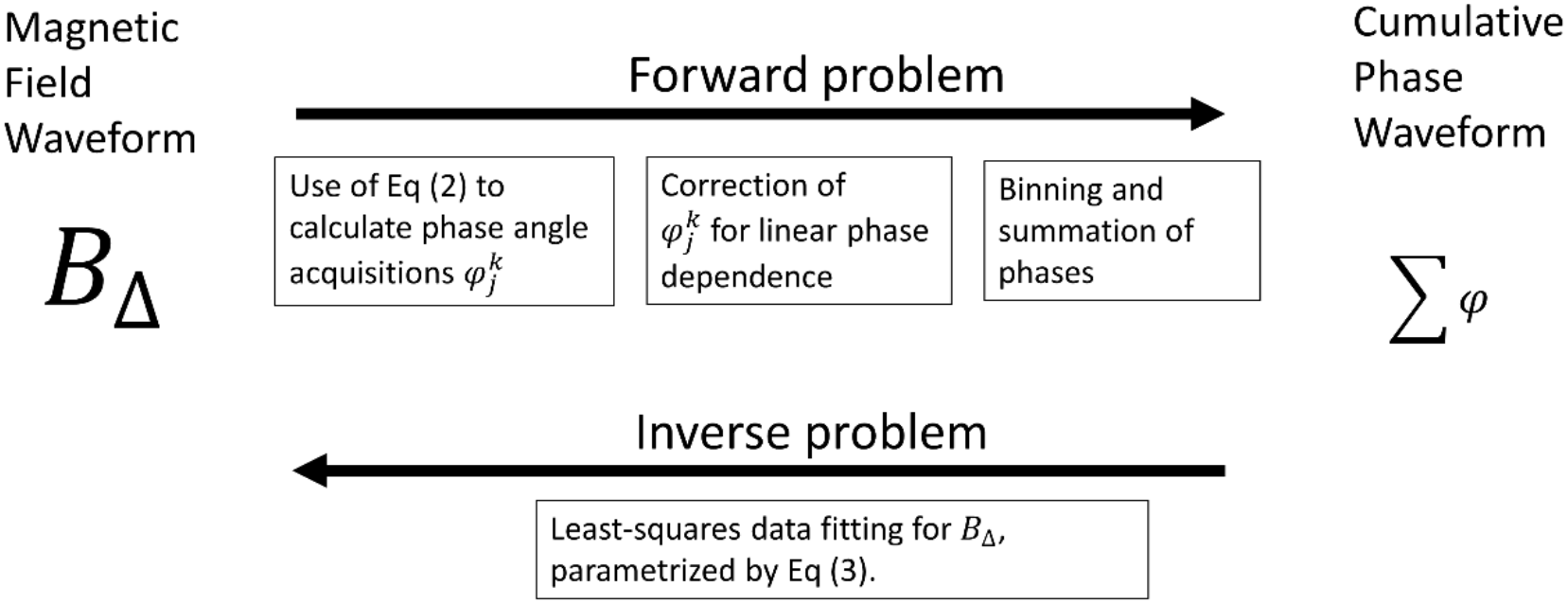
Schematic showing the mathematical relationship between the oscillatory magnetic field, *B*_Δ_, and the resulting cumulative phase waveform, ∑*φ*, that is measured experimentally. The forward problem consists of calculating ∑*φ* from knowledge of *B*_Δ_. The inverse, or ill-posed, problem is the experimentally relevant problem in which *B*_Δ_ is unknown. Our solution of the inverse problem involves parametrizing *B*_Δ_ using Fourier coefficients and then solving for the coefficients using least squares fitting.

## Methods

### Solenoid

The solenoid was constructed from 50 feet of 1/8″-diameter copper refrigerator tubing, wound into nine loops with a diameter of 19 inches. Adjacent loops were separated by rubber stoppers, which also provided structural rigidity (Figure 4). The solenoid was mounted on plastic shelving and positioned adjacent to the scanner. Its central axis was aligned with the bore axis, placing the solenoid center approximately 1.2 m from magnet isocenter (Figure 4). The magnetic field generated by the external solenoid was characterized experimentally using MR spectroscopy measurements at scanner isocenter; details are provided in Supplemental Note S1. Human measurements were performed with the coil at a fixed location approximately 11 inches behind the MRI bore opening.

**FIG. 4.**
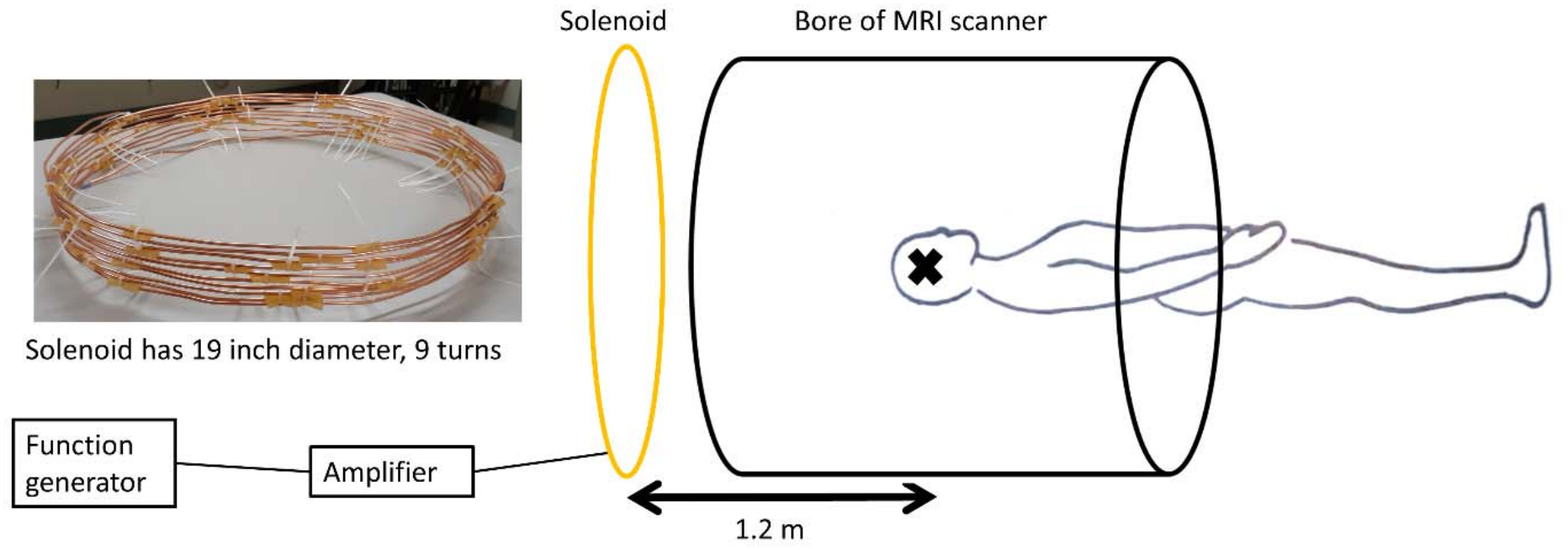
A schematic of the components of the solenoid relative to the MRI scanner. The function generator and amplifier were placed in the scanner control room and connected to the solenoid using a BNC cable that was routed through the patch panel. The solenoid creates controlled, time-varying magnetic field fluctuations that can be detected in the human “phantom” brain using our analytic method.

Waveform signals were generated in the scanner control room using a waveform generator (Model 33600A, Keysight, Santa Rosa, CA). The signal was amplified by a homemade amplifier and delivered to the solenoid through the scanner patch panel via a BNC cable. During solenoid-on conditions, the waveform consisted of a 10 Hz sinusoid at either 0.5 Vpp or 1.0 Vpp. Control data were acquired with the solenoid off, during which no signal was generated and the amplifier was disabled.

An Analog Discovery Pro oscilloscope (Model ADP3450, Digilent, Pullman, WA) was used throughout all experiments to simultaneously record: (1) the MRI pulse trigger marking the start of each acquisition, (2) the amplified signal delivered to the solenoid, and (3) the waveform generator trigger indicating waveform initiation. These signals were used to synchronize MRI data with the magnetic field waveform.

### Scanning protocol

MRI data were acquired on human subjects with approval from the Institutional Review Board (IRB). Imaging was performed on a Siemens Prisma 3T scanner using a 64-channel head coil. High-resolution anatomical images were obtained with a 3D T1-weighted MPRAGE sequence (TR/TE = 1900/2.32 ms, inversion time = 900 ms, FOV = 230 × 230 mm², 0.9 mm isotropic resolution, GRAPPA acceleration factor = 2). The scan was acquired sagittally, with additional coronal and axial reformats used for voxel placement.

Single-voxel MR-MFTR data were acquired using a PRESS sequence with TR = 321 ms, TE = 33 ms, flip angle = 40°, 2500 Hz nominal (5000 Hz raw) bandwidth, and 512 nominal (1024 raw) complex points per echo. No water suppression or frequency offset was applied, and 360 averages were collected. A TR of 321 ms was chosen because it is not an integer multiple of the 100 ms period of the magnetic field waveform, enabling sampling at 100 unique temporal offsets relative to the magnetic field cycle (Figure 5a).

**FIG. 5.**
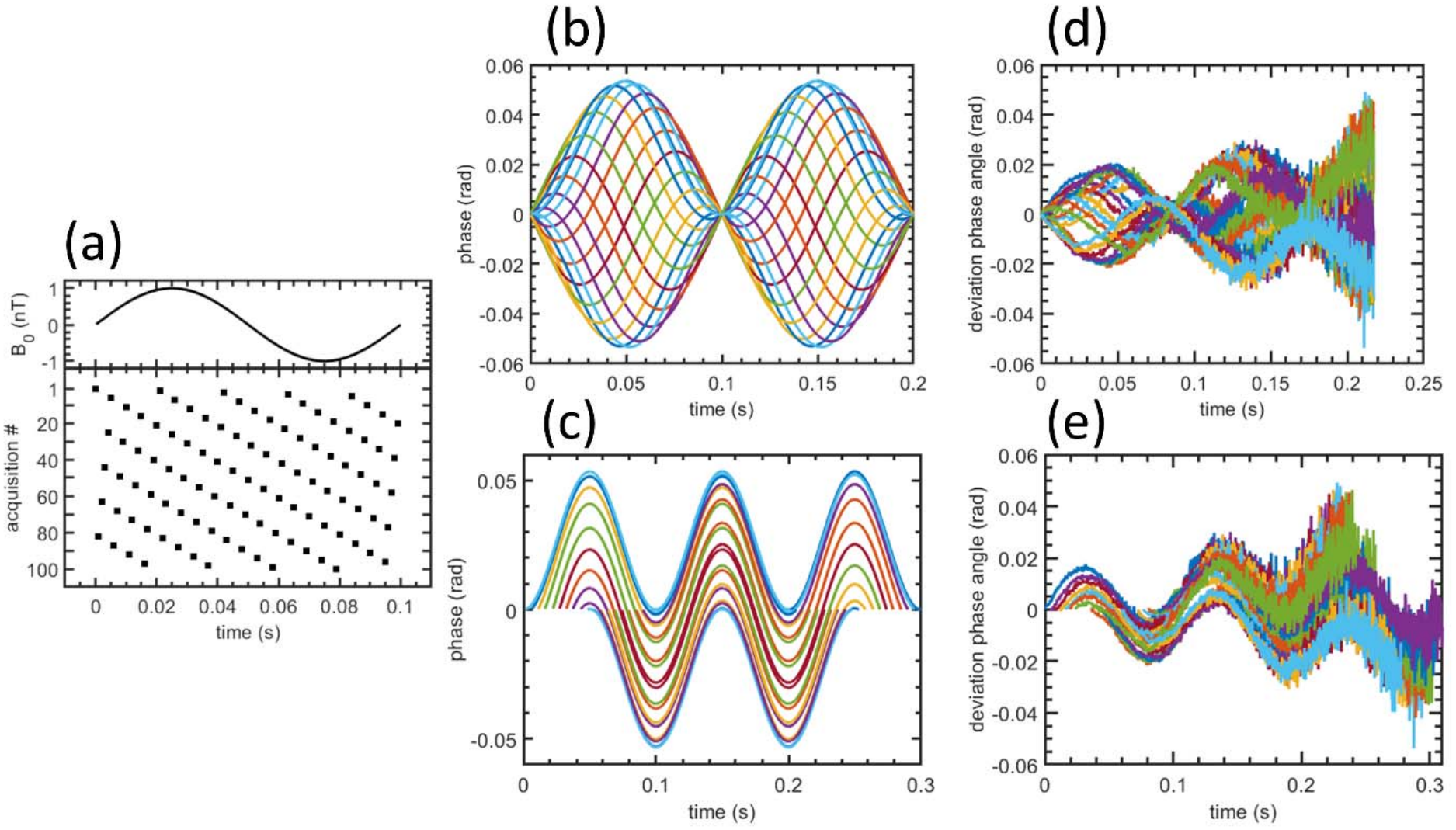
(a)-(c) Data simulation for method conceptualization. (a) The upper panel shows a 1 nT sinusoidal MFT with a period 0.1 s. The lower panel shows acquisition start times for the first 100 acquisitions for our TR=321 *m*s pulse sequence, relative to this MFT. (b) Because of the variation in start times, the first 20 of these acquisitions each show different phase waveforms, calculated from Eq. (3). (c) By shifting the phase waveforms by the start times shown in (a), the phase waveforms are brought into phase alignment. A cumulative phase waveform is calculated from these waveforms by folding them into a single period, and then binning and summing them. (d)-(e) As a qualitative, proof-of-concept, comparison we also show parallel data obtained by scanning a standard Siemens 2L phantom with the solenoid next to the scanner bore and oscillating at 9.56 Hz and 1 Vpp. The MR-MFTR acquisition resembled the single voxel scan reported below from the human brain (cf. Figure 6-7), except for TR = 350 *m*s and voxel size = 20 *m*m^3^. (d) The deviation of the phase angle from the average of all acquisitions, for 20 acquisitions. (e) The shifting of these phase angles based on their acquisition times relative to the MFT produced by the solenoid.

Simulations of phase evolution induced by a 1 nT sinusoidal magnetic field (Eq. 2) illustrate that individual acquisitions exhibit different phase trajectories due to varying offset times (Figure 5b). After temporal alignment, these trajectories become phase coherent (Figure 5c), enabling construction of a cumulative phase waveform through folding, binning, and summation. Phantom data show qualitatively similar behavior (Figure 5d–e).

Voxels were placed in both white and gray matter. White matter was chosen for its lower noise and potential for coherent neural magnetic fields, while gray matter was chosen due to its larger expected magnetic signals from excitatory postsynaptic potentials. Initial scans used a 15-mm isotropic voxel placed in the right optic radiation. Additional scans placed voxels within the right primary visual cortex, including adjacent white matter. Both locations were also scanned with a 25-mm isotropic voxel, yielding four placement/size combinations (Figure 6).

**FIG. 6.**
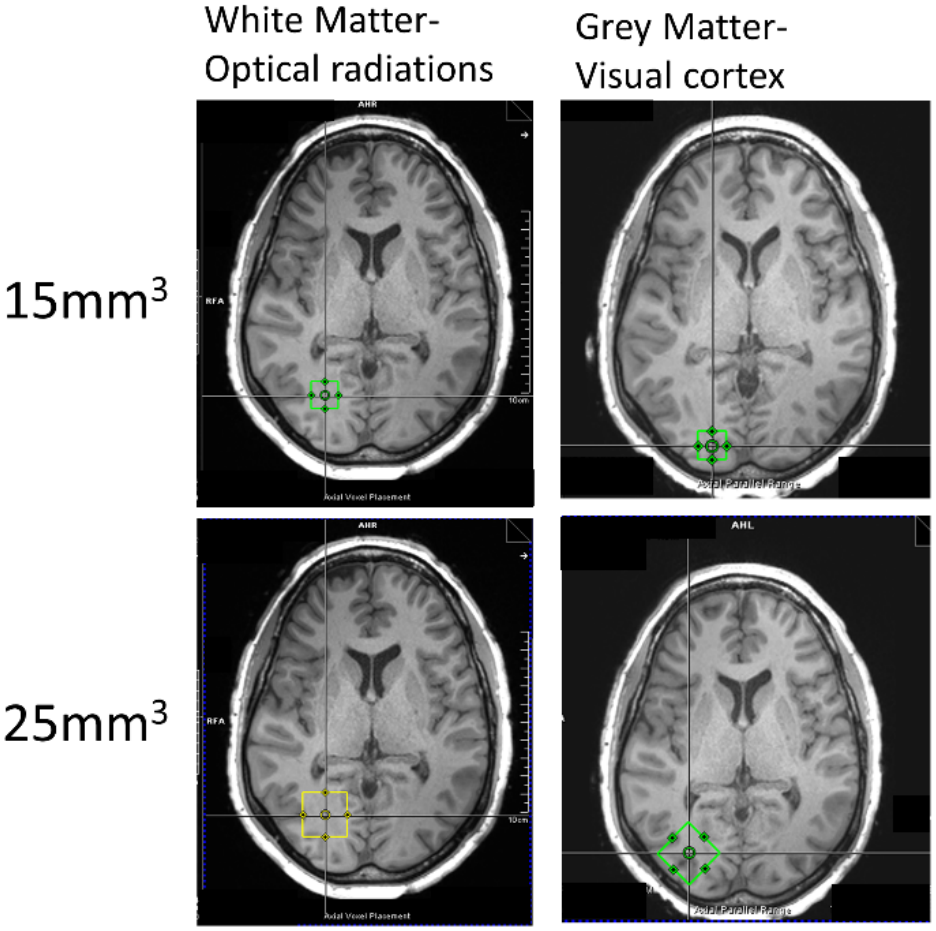
Representative voxel placements in the right hemisphere optic radiation, or occipital white matter (left side of figure) and the right hemisphere visual cortex (right side of figure). Voxel sizes were either 15-mm isotropic voxel (upper half of figure) or 25-mm isotropic voxel (lower half of figure).

In some sessions, simultaneous EEG data were collected using a 64-channel MR-compatible EEG system (BrainProducts) following previously published procedures. These data are not analyzed further in the present study.

### Data analysis

Data were postprocessed using code adapted from the FID-A toolbox (61). Complex time-domain data from individual receive coils were manually exported and combined using a weighted recombination procedure that matched phases and normalized amplitudes prior to summation. The resulting coil-combined data were used for all analyses.

MR-MFTR analysis consists of post-processing the data to obtain corrected phase angles, binning and summing them to calculate cumulative phase waveforms, Σ*φ*, One challenge of this method was choosing the acquisition cutoff time, *t_max_*, for the inclusion of data from the spin echo. The challenge was to use the maximum extent of data possible without it being too degraded by high noise at the end of the acquisition due to signal dephasing. Our method empirically selects optimal values of *t_max_* that maximizes the signal-to-noise ratio of Σ*φ*. The cumulative phase waveform at the optimal value of *t_max_* is then used to computing the corresponding magnetic field waveforms, *B*_Δ_, using the numerical inverse method described in the Theory section. The processing pipeline is summarized in Figure 7 and described below.

**FIG. 7.**
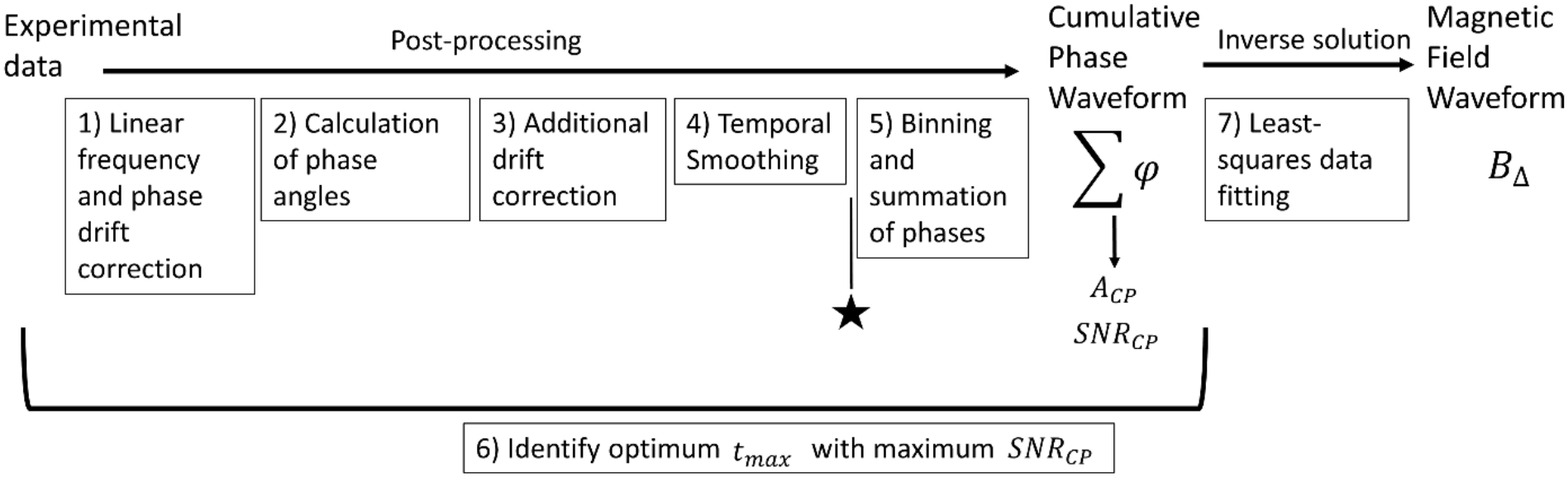
Data analysis pipeline. Steps 1) to 5) were performed for multiple values of acquisition cutoff, *t_max_*, to determine its optimum value. The steps consist of 1) removing the linear frequency and starting phase variations across acquisitions, 2) calculating phase angles in each echo or FID, 3) performing an additional drift correction by smoothing each time point in the echo or FID across acquisitions 4) smoothing the phase angle evolution within each echo or FID, and 5) binning the phase angles based on their timings relative to the MFT, and summing the phase angles within each bin to calculate a cumulative phase waveform, Σ*φ*. The signal-to-noise ratios of cumulative phase waveforms are then used to 6) identify the optimum *t_max_* value, which is used for subsequent analysis. This analysis consists of 7) solving the inverse problem to estimate the corresponding magnetic field waveform, *B*_Δ_, and testing the statistical significance of the amplitude, *A_CP_*, of Σ*φ* at the optimum *t_max_* value. This is done by comparing *A_CP_* with alternative values computed from 500 random permutations of acquisitions, performed before step 5), indicated by the star.

#### Linear Frequency and Phase Correction

The first processing step removes acquisition-specific frequency and phase offsets arising from physiological and instrumental sources. These may include respiration-induced susceptibility changes, scanner drift, motion-related field perturbations, and cardiac-related fluctuations. Because these effects vary slowly relative to the magnetic field timecourses of interest, they are approximated as linear phase evolution during each acquisition (Figure 7, step1).

The linear frequency and phase correction was performed using spectral registration implemented in FID-A. For each acquisition, frequency (f) and phase (θ) values were estimated by fitting the complex signal *S*(*t*) to a reference signal (the average of all acquisitions) using nonlinear least squares minimization.(62) The fitted signal *G*(*t*, *f*, *θ*)is related to the acquired data by

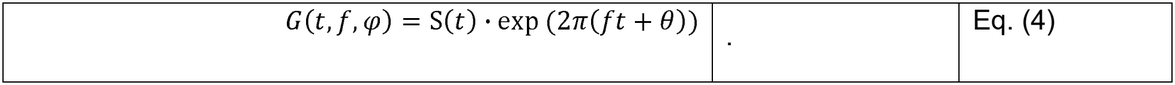

Fitting was restricted to sample times *t* < *t_fit_*, while the resulting parameters were applied to the entire echo.

#### Phase Angle Calculation and Additional drift correction

Phase angles were computed from the corrected complex data (Figure 7, step 2). The phase of the mean acquisition was then subtracted from each acquisition to yield deviation phase angles *φ_d_*.

Residual drift remained in *φ_d_*, particularly at later echo times. For each echo time point, drift was estimated by smoothing *φ_d_* across acquisitions using a moving average filter of length *N_drift_* (Figure 7, step 3). Subtracting this estimate yielded drift-corrected deviation phase angles.

#### Temporal smoothing and Binning

The drift-corrected phase angles were smoothed across each echo using a centered moving average of length *N_smooth_* (Figure 7, step 4). These fully corrected phase angles, φ, were then binned into *N_bins_* = 20= 20 equal divisions across the 100 ms magnetic field cycle (Figure 7, step 5). Bin assignment was determined using timing information from the oscilloscope recordings, which linked MRI acquisition times to the phase of the solenoid waveform. This produced cumulative phase waveforms, ∑*φ*.

Because phase noise increases at long echo times, data beyond a cutoff time *t_max_* were excluded. Processing parameters were *t_fit_*= 0.01 s, *N_drift_*= 7, and *N_smooth_* = 160.

#### Identification of optimum *t_max_* for maximum cumulative phase signal-to-noise ratio

Cumulative phase waveforms were generated for a range of *t_max_* values. The signal-to-noise ratios, *SNR_Cp_*, of the cumulative phase waveforms were calculated to identity the optimum value of *t_max_*. Values of *SNR_Cp_* were computed by fitting ∑*φ* to a sinusoidal model using least-squares optimization. Fit parameters included amplitude (*A_Cp_*), phase shift, and offset. *SNR_Cp_* was defined as *A_Cp_* divided by the standard deviation of the residuals between the fitted and measured waveforms. Optimum values of *t_max_* were used for all subsequent calculations.

#### Magnetic Field Waveform Calculation

Cumulative phase waveforms Σ*φ_j_* were converted into magnetic field waveforms *B*_Δ_ using the numerical inversion described in the Theory section (Figure 7, step 6).

#### Comparison with Null Data

Two validation approaches were used. First, cumulative phase waveforms were computed from solenoid-off data, where phase assignment relative to the magnetic field is arbitrary. Ten evenly spaced phase offsets were tested across the 100 ms period, and the resulting range of *A_Cp_* values was reported.

Second, statistical significance was assessed using permutation testing. For solenoid-on data, 500 surrogate *A_Cp_* values (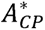) were computed by randomly permuting acquisition order while keeping all other processing steps unchanged. P-values were calculated from the rank of the measured *A_cp_* relative to the surrogate distribution.

#### Simulations

Simulations were conducted to validate the numerical inversion procedure. A known oscillatory magnetic field, derived from the inverse solution, was imposed on solenoid-off data. The magnetic field was converted to phase offsets using Eq. (2). These phase offsets were used to shift the phase values of solenoid-off data, producing simulated data. The simulated data were processed using the same pipeline applied to experimental solenoid-on data. Resulting cumulative phase waveforms were compared with experimentally measured waveforms to verify consistency.

## Results

The four initial scans focused on collecting data in optic radiation white matter using a 15-mm isotropic voxel (see first four rows of Table 1). The estimated frequency offsets were strongly correlated with the respiration belt signal (Figure 8), indicating that respiration was a major contributor to the measured low-frequency field fluctuations.

**FIG. 8.**
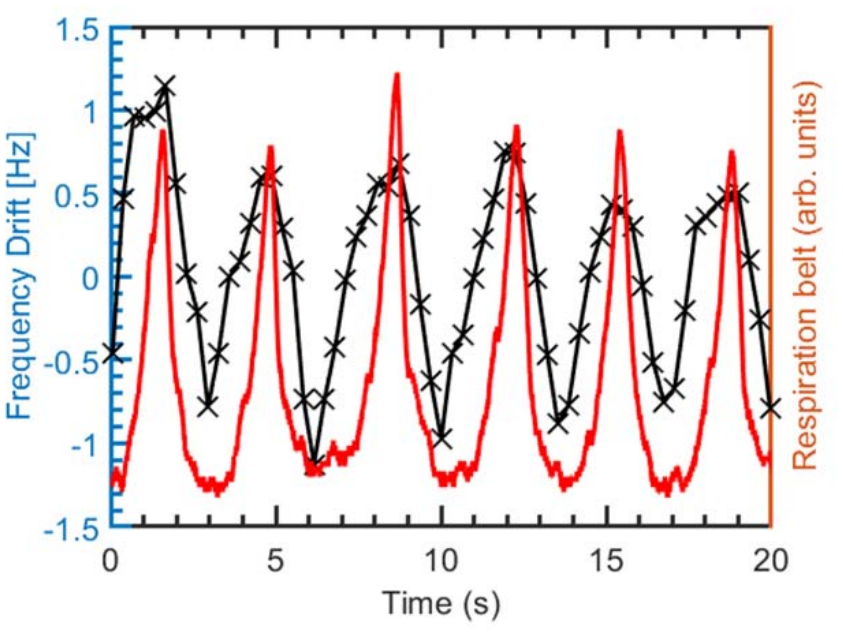
TR-wise linear frequency values acquired from the solenoid-on condition (0.5 Vpp) during Scan Session A on Subject 1 are shown by the black x’s and the solid black lines. The solid red lines indicate the breathing signal as measured by a respiration belt. The measurements of TR-wise frequency and phase values, (step 1 of Figure 7), allows for their removal from the fid or echo data prior to using the data to construct cumulative phase waveforms.

**Table 1.** Results from MFTs measured in the human brain, produced by the solenoid driven by a 0.5 Vpp signal and a 1.0 Vpp signal. Results are obtained from 5 scan sessions (labeled A-E) and three subjects (labeled 1-3). Each unique combination of voxel size and location is outlined by a box, with the first four columns obtained using a 15-mm isotropic voxel in the white matter. The table indicates the size of the voxel used, the location of the voxel within the brain (WM for optic radiation white matter, and GM for visual cortex grey matter), and whether the subject was wearing an EEG cap. For each of the two solenoid amplitude levels, we report the measured amplitude of the magnetic field, in nano-Tesla, and the measured SNR, *SNR_Cp_*. The final column reports the ratio of the measured amplitudes (expected ratio is 2.0). Data from Subject 3 include both voxel sizes and both voxel placements. The images of voxel placement shown in Figure 6 were obtained from this subject during Scan Sessions D and E.

|  |  |  |  |  | **0.5 Vpp** |  | **1.0 Vpp** |  |  |
| Scan Session | Subject | Voxel size | Voxel location | EEG cap? | Amp (nT) | SNR | Amp (nT) | SNR | Amp Ratio 1.0/0.5 |
|---|---|---|---|---|---|---|---|---|---|
| A | 1 | 15 | WM | no | 0.30 | 15.4 | 0.64 | 38 | 2.1 |
| B | 2 | 15 | WM | no | 0.51 | 25.4 | 0.72 | 28.3 | 1.4 |
| C | 3 | 15 | WM | yes | 0.60 | 14.9 | 1.03 | 26.4 | 1.7 |
| D | 3 | 15 | WM | yes | 0.62 | 23 | 0.88 | 38.3 | 1.4 |
| D | 3 | 25 | WM | yes | 0.48 | 28.3 | 1.02 | 53.3 | 2.1 |
| E | 3 | 15 | GM | yes | 0.42 | 16.6 | 0.6 | 20.6 | 1.4 |
| E | 3 | 25 | GM | yes | 0.46 | 20.9 | 0.92 | 49.6 | 2.0 |

The magnitude of the frequency changes due to breathing were found to shift the center frequency by approximately 1 Hz in both the positive and negative directions. A peak-to-peak variation of 2 Hz corresponds to 47 nT of variation on the local magnitude field. This is far greater than the <1 nT expected magnitude of magnetic field changes due to NMFs. This difference underscores the importance of removing slow magnetic field changes (step 1 of Figure 7), to facilitate the reconstruction of NMFs.

Following the data analysis pipeline shown in Figure 7, we calculated cumulative phase waveforms, ∑*φ*, for acquisition cutoff values, *t_max_*, ranging from 0.02 to 0.14 s. The resulting waveforms were sinusoidal in shape and used to calculate values of *SNR_Cp_*. Plots of *SNR_Cp_* as functions of t_max_ exhibited maxima in the range of 0.06 to 0.1 s. Values of t_max_ corresponding to the maxima were used for all subsequent analyses. Representative plots of *SNR_Cp_* as functions of *t_max_*, acquired Scan Session A on Subject 1, are shown in Figure 9(a). The cumulative phase waveforms, ∑*φ*, at the optimum values of t_max_ are shown by the blue squares in Figure 9(b).

**FIG. 9.**
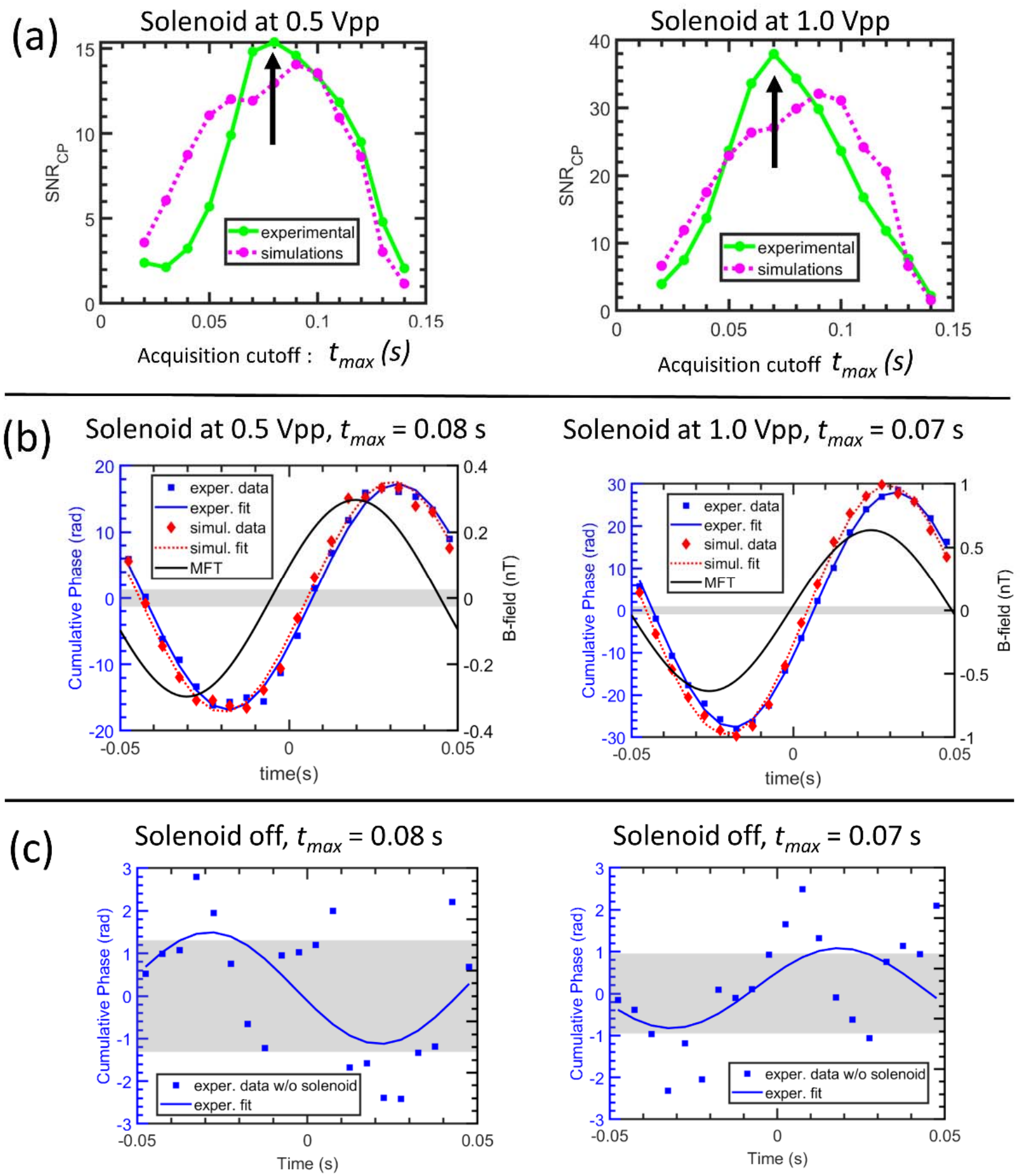
Representative MR-MFTR results obtained with solenoid-generated magnetic field oscillations at 10 Hz, driven at amplitudes of 0.5 Vpp (left) and 1.0 Vpp (right). Measurements were obtained from a 15-mm isotropic voxel positioned in the white matter of the optic radiation (Subject 1, Session A). (a) Green circles show the signal-to-noise ratio (*SNR_CP_*) of the solenoid-on cumulative phase waveforms as a function of acquisition cutoff time (*t_max_*). Vertical arrows indicate the maximum *SNR_CP_*, occurring at *t_max_* =0.08 s and 0.07 s for 0.5 Vpp and 1.0 Vpp, respectively. Magenta circles show simulated *SNR_CP_* values obtained by applying the reconstructed magnetic field timecourses (MFTs) to solenoid-off MR data, as described in the Methods. (b) Blue squares show cumulative phase waveforms obtained at the optimal *t_max_* values, with sinusoidal fits shown as blue solid lines. Black solid lines show the reconstructed MFTs, expressed in nanotesla (nT) on the right vertical axes, obtained using the inverse solution described in the Theory section. Red diamonds show simulated cumulative phase waveforms generated by applying these MFTs to solenoid-off MR data. Gray horizontal bands indicate the maximum amplitudes obtained from 10 cumulative phase waveforms reconstructed from solenoid-off data using the same optimal *t_max_* values. These amplitudes were more than an order of magnitude smaller than those obtained with the solenoid on. (c) Expanded view of the solenoid-off results represented by the gray bands in (b). Blue squares show the individual cumulative phase waveforms, with sinusoidal fits shown as blue solid lines.

The amplitudes, *A_Cp_*, of the cumulative phase waveforms from Figure 9(b) are 17.1 and 27.9 radians for 0.5 Vpp and 1.0 Vpp, respectively (see solid blue lines in Figure 9(b)). By contrast, the maximum amplitudes, *A_Cp_*, from the 10 control MFT reconstructions, collected during the solenoid-off condition, is 1.31 and 0.96 radians, for the *t_max_* = 0.08 s and 0.07 s values (which matched *t_max_* values used at 0.5 Vpp and 1.0 Vpp, respectively) (see grey shaded areas in Figure 9(b)). The vast difference between *A_cp_* values acquired from solenoid-on and solenoid-off conditions was reproduced in all experiments. The much lower values of *A_cp_* obtained from the solenoid-off condition leads us to conclude that the observed cumulative phase waveforms are produced by the magnetic fields generated by the solenoid. Furthermore, for all scan sessions the amplitudes, *A_Cp_*, of the cumulative phase waveforms were greater than all values of 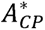 calculated from 500 random permutations of the acquisitions, further confirming that the *A_cp_* values we observe do not arise from measurement noise (*p* <0.002).

Next, we calculated the magnetic field waveforms underlying the observed phase data. Specifically, applying the inverse problem solution described in the Theory section, we used the cumulative phase waveforms, ∑*φ*, to solve for the MFT, *B*_Δ_. In this case ∑*φ* was parametrized with a single harmonic such that *N_B_* = 1 in Eq. (3). The resulting MFTs are shown by the black lines in Figure 9(b). The MFTs are sinusoids with amplitudes of 0.3 and 0.64 nT for 0.5 Vpp and 1.0 Vpp, respectively. The ratio of MFT amplitudes is 2.1, which is similar to the expected ratio of 2. The approximate scaling of the recovered MFTs with the voltage amplitude of the solenoid is consistent with our conclusion that the observed cumulative phase waveforms are produced by the magnetic fields generated by the solenoid.

To further validate our method, we used the calculated MFTs to perform simulations on the data acquired using the solenoid-off condition. This involved using the MFT to calculate phase offsets and applying these phase offsets to solenoid-off data. The resulting simulated cumulative phase waveforms, ∑*φ*, closely match the experimentally measured cumulative phase waveforms, as shown by the red diamonds in Figure 9(b).

We also obtained similar results using a 25-mm isotropic voxel in the white matter (Scan Session D in Table 1), and using 15-mm and 25-mm isotropic voxels placed within the mixed grey and white matter regions of the visual cortex (Scan Session E in Table 1). These data demonstrate that within the human brain we can measure high SNR (>15) solenoid produced MFT’s of amplitude in the sub-nanotesla range within 120 s of scan time from single isotropic voxel of 15 mm.

We next demonstrate the effectiveness of the three corrections that we employ: the linear frequency and phase correction, the additional drift correction, and the temporal smoothing correction (Figure 7, steps 1, 3, and 4, respectively). We do this by reprocessing the data acquired from Scan Session E, with a voxel size of 15-mm isotropic voxel, and the solenoid amplitude at 1.0 Vpp, but only using the final 90 seconds of the acquisition instead of the entire 120 s acquisition. The reprocessing was first performed using all three corrections, obtaining *SNR_Cp_*=22.7. We then repeated the reprocessing three times, each time omitting one of these corrections while still performing the other two corrections. When the linear frequency and phase correction is removed, *SNR_Cp_*=3.3. When the additional drift correction is removed, *SNR_Cp_*=11.4. When the temporal smoothing correction is removed, *SNR_Cp_*=12.1. We conclude that each of these corrections substantially improves our ability to resolve cumulative phase waveforms.

## Discussion

Here we demonstrate the use of MR-MFTR for measuring MFTs. Numerous prior studies have attempted to *detect* and *map* neuronal activation using MRI methods (24,37). A major challenge in neuronal-current MRI has been the difficulty of distinguishing putative neuronal signals from physiological and instrumental confounds. Many prior studies have therefore focused on demonstrating the existence of a detectable MRI signal associated with neuronal activity. While such observations are important, signal detection alone may not provide definitive evidence of a neuronal origin. In contrast, MR-MFTR is designed to reconstruct the temporal evolution of the underlying magnetic field. A measured magnetic field timecourse could be directly compared with independent electrophysiological recordings or expected neurophysiological waveforms, providing a substantially stronger test of the neuronal origin of the signal than detection alone.

The ability to measure magnetic field timecourses may therefore represent an important advance for the field of neuronal-current MRI. Rather than asking whether a statistically significant MR signal change is present, MR-MFTR makes it possible to ask whether the recovered magnetic field waveform exhibits the temporal characteristics expected of the underlying neuronal process.

Our approach to MR-MFT uses post-processing steps, including the linear frequency and phase correction, followed by binning of phase angles according to the corresponding MFT time at acquisition. These data are summed into a cumulative phase waveform, and least-squares fitting is then used to recover the underlying MFT. We demonstrate this method by measuring MFTs in the human brain produced by a solenoid placed adjacent to the MRI scanner. The results show that MFTs with high signal-to-noise ratio (SNR > 15), durations of 100 ms, and amplitudes in the sub-nanotesla range can be reconstructed within 120 seconds of scan time from a single 15-mm isotropic voxel.

A key advantage of this approach is that it overcomes limitations of prior work in which data collection was synchronized to a single phase or time point of the MFT (2). In those studies, measurements were constrained by the duration of the high-SNR MR signal within the free induction decay (FID) or echo, typically ∼35 ms. Here, the MFT is reconstructed from acquisitions distributed across many phases of the waveform. For periodic signals, this can be achieved when the MR acquisition interval is not commensurate with the stimulus period, ensuring that successive acquisitions sample different phases of the MFT. More generally, MR-MFTR requires only knowledge of the timing or phase of the MFT at each acquisition and does not require synchronization to a fixed oscillatory period. As a result, the method can accommodate MFTs exhibiting frequency variability and intermittent phase resetting. By reconstructing the waveform from multiple acquisition start times, MR-MFTR permits measurement durations that extend far beyond the acquisition window. This expands potential applications beyond short evoked potentials to longer-duration event-related potentials/fields and oscillatory activity, including spontaneous neuronal rhythms such as those in the alpha band.

This study emphasizes quantification of MFT magnitude and morphology, relying primarily on MR phase measurements because the rate of phase change is directly proportional to magnetic field strength. In contrast, many previous studies focused on detection, often using both magnitude and phase signals. Whether magnitude or phase is more effective for detecting neuronal magnetic fields (NMFs) remains an open question. Magnitude-based detection relies on signal dephasing caused by local magnetic field inhomogeneities generated by neuronal structures such as dendrites, dendritic bundles, or axons (26,59,63). Early studies in vitro (64) and in humans (33,34,57,65,66) reported success using MR magnitude to detect NMFs. However, these findings have proven difficult to replicate (31,32,36,44,47,53). More recent approaches designed to enhance sensitivity to oscillatory NMFs (28,39,56) have shown greater promise (30,54). In contrast, MR phase measurements rely on the coherent summation of magnetic fields. The aligned structure of dendrite bundles or axons produces dipolar magnetic fields extending over millimeter to centimeter scales, as seen in magnetoencephalography (MEG) (24). When MR voxels sample a sufficiently homogeneous portion of this dipole field, cancellation effects are reduced, enabling phase-based detection. Theoretical (45) and experimental studies suggest phase measurements may be more sensitive than magnitude measurements (40). Phase-based detection has been reported in humans (25,32,41), although not consistently replicated (43). In vitro studies also indicate higher sensitivity of phase to NMFs (48,49). For example, Ref. (49) demonstrated that phase measurements were more sensitive than magnitude measurements when detecting action potentials in a single axon, with temporal resolution requirements on the order of 1 ms. Extending such measurements to larger structures such as white matter tracts depends on factors including neuronal synchrony (26,67). Other proposed methods for detecting NMFs include Lorentz force measurements (55) and conductivity-based approaches (29).

A major challenge in detecting NMFs is physiological noise (37,43). Our results confirm that physiological magnetic-field fluctuations are a major confound. In our data, respiration produced frequency shifts of approximately ±1 Hz and was the most readily observable source of field variation. However, cardiac pulsation, motion, and other physiological effects may also contribute. The phase-linearization step does not rely on identifying a specific physiological source; instead, it removes the component of phase evolution that is approximately linear during each acquisition. Residual higher-frequency physiological fluctuations remain part of the noise term and may be further modeled in future implementations. Previous strategies include using spin echoes to suppress slow-varying fields (25,27), although this reduces temporal resolution by restricting measurements to echo times. Dynamic shimming has also been proposed to mitigate physiological noise (26,37,68). Other approaches use frequency-domain separation to isolate neuronal oscillations (e.g., alpha band) from low-frequency contributions (43), or target stimulation frequencies distinct from breathing frequencies (33). Given the magnitude of physiological and instrumental magnetic field fluctuations, we instead remove the linear phase dependence on time within each acquisition. Importantly, this correction is not specific to respiration. Any disturbance that is approximately linear over the duration of an acquisition contributes to the estimated frequency and phase terms and is therefore removed, regardless of whether it arises from respiration, cardiac pulsation, scanner drift, or motion. The method thus operates on the temporal characteristics of the phase evolution rather than on the physiological origin of the disturbance. To our knowledge, this is the first application of such a correction in this context, and we demonstrate that it substantially improves the SNR of cumulative phase waveforms. The blood-oxygen-level-dependent (BOLD) signal represents another confound. Several studies have attempted to separate BOLD effects using modeling or experimental design (34,35,47,53). However, variability in neuronal response timing can still produce apparent NMF signals, complicating reproducibility (24). Phase-based measurements may reduce sensitivity to BOLD-related confounds (68). Furthermore, our ability to quantify MFT morphology and magnitude offers a pathway toward more robust characterization beyond simple detection.

The experimental validation employed an externally generated magnetic field that was approximately aligned with *B*_0_. This geometry was chosen to provide a well-controlled test of the MR-MFTR reconstruction framework. In contrast, neuronal current sources produce magnetic fields with complex spatial distributions, and only the component parallel to *B*_0_ contributes to first-order MR phase accumulation. Consequently, the detectability of neuronal magnetic fields will depend not only on their magnitude but also on their spatial orientation and organization. The present work therefore should be viewed as a validation of the temporal reconstruction methodology rather than as a demonstration that all challenges associated with MRI-based detection of neuronal magnetic fields have been overcome.

A limitation of the present work is the relatively large voxel size. Future studies will investigate reducing voxel dimensions and incorporating multi-voxel imaging. As in magnetic resonance spectroscopy (MRS), single-voxel approaches can maximize SNR and are sufficient for many applications, though spatial mapping remains an important future direction.

The optimal voxel size depends on the spatial coherence of NMFs. Because MR-MFTR operates at the macroscale, sensitivity depends on factors including single-neuron field distributions, summation across populations, and temporal synchrony (24,26,37,45,63). The feasibility of such measurements is supported by MEG, which detects alpha-band signals of ∼0.1–1 pT at the scalp (22). Magnetic field strengths within brain tissue are expected to be higher, on the order of ∼0.1 nT (24). Detecting such fields with MR-MFTR depends on their spatial extent, but the centimeter-scale sources observed in MEG suggest that large voxel sizes may be advantageous, although further investigation is required.

While we demonstrate feasibility with sufficient SNR, we have not yet directly measured endogenous NMFs in humans. A limitation is that spontaneous, non-time-locked oscillations require external timing references (e.g., EEG) for reconstruction. Although MR-MFTR can capture arbitrary waveforms (Figure 2b), this study is limited to sinusoidal signals of ∼0.1 s (alpha range). Additional limitations include small sample size, limited voxel configurations, and no spatial variation analysis. The homogeneous MFTs observed here were generated by an external solenoid rather than intrinsic neural sources.

The central contribution of this work is demonstrating how echo or FID data can be used to recover MFTs, extending MRI beyond imaging and spectroscopy into direct measurement of magnetic field timecourses at scanner sampling rates. By enabling reconstruction of MFTs that exceed the duration of individual acquisitions, MR-MFTR broadens the range of measurable neural dynamics. Although the present work does not demonstrate measurement of neuronal magnetic fields, MR-MFTR may provide a useful framework for future investigations. A particular advantage of waveform reconstruction is that the recovered magnetic field timecourse can be compared with independently measured electrophysiological signals. More generally, MR-MFTR shifts the emphasis from establishing the presence of a candidate signal to characterizing its temporal structure. Such comparisons may provide a more stringent assessment of neuronal origin than detection of a signal change alone. While the long-term goal is measurement of localized neuronal magnetic fields, potential applications also include MFTs arising from cardiac or muscular activity, transcranial magnetic stimulation (TMS) (30), eddy currents (2), and temperature-dependent magnetic field variations (1).

## Acknowledgments

This work was conducted in part at the Biomedical Imaging Center of the Beckman Institute for Advanced Science and Technology at the University of Illinois Urbana-Champaign (UIUC-BI-BIC).

We are grateful to Prof. Andrew Webb and Dr. Kwan-Jin Jung for helpful discussions and support, and to Ryan Adolph for help with data processing.

We are grateful to John Rosheck at the University of Illinois School of Chemical Sciences Electronic Services for the construction and testing of the amplifier used in this study.

## Use of Artificial Intelligence

Microsoft 365 Copilot was used as an AI-assisted research and writing tool during manuscript preparation and revision. Its contributions included editing for clarity and concision, suggesting organizational improvements, discussing scientific and methodological questions, evaluating alternative interpretations, and assisting in drafting manuscript text. AI was not involved in formulating the original research question, designing, or conducting the experiments, collecting the data, or developing the original data-processing pipeline. The authors critically evaluated all AI-generated suggestions and retain full responsibility for the scientific content, analyses, interpretations, and conclusions.

## Data Availability Statement

Data and analysis codes will be made available upon journal publication.

