## Supplemental Note 1 for "The use of Magnetic Resonance for Magnetic Field Timecourse Recording at sub-TR resolution: MR-MFTR"

**Supplemental Note S1. Characterization of the Solenoid Magnetic Field**

The purpose of this analysis was to verify that the external solenoid generated magnetic fields of the expected magnitude and to characterize the frequency dependence of the field measured at scanner isocenter.

The solenoid consisted of 50 ft (15.2 m) of 1/8-inch copper refrigerator tubing wound into 9 turns of diameter 19 inches (48.3 cm). The center of the solenoid was positioned approximately 1.2 m from scanner isocenter.

For a circular coil, the magnetic field on the symmetry axis is

| $B\left( z \right)=\frac{\mu_{0}NIR^{2}}{2\left( R^{2}+z^{2} \right)^{3/2}}$ | , | Eq. (S-1) |
| --- | --- | --- |

where $N$ is the number of turns, $R$ is the coil radius, $z$ is the distance from the coil center, and $I$ is the coil current in amperes.

Substituting the geometry of our solenoid (N=9, R=0.241 m, z=1.2 m) yields

| $B\approx180 I nT$ | . | Eq. (S-2) |
| --- | --- | --- |

.

To characterize the static magnetic field, we scanned a standard Siemens 2 L phantom using a Single Voxel Spectroscopy (SVS) acquisition while the solenoid was positioned adjacent to the scanner bore and driven with a square waveform of frequency 0.048 Hz and amplitude 0.9 V. The acquisition consisted of a PRESS pulse sequence with TR = 350 ms, TE = 90 ms, flip angle = 90°, bandwidth = 5000 Hz, 1216 complex points per echo, and a voxel size of 40 × 40 × 40 mm³. Data were acquired using a Siemens 20-channel head coil. No water suppression or frequency offset was applied, and 1024 averages were collected.

We used spectral registration (1) to identify the frequency and phase values for each TR, only fitting data acquired before the cutoff time $t_{max}$= 0.1 s. Frequency values were converted to magnetic field values, $B_{0}$, using the gyromagnetic ratio. A plot of $B_{0}$ values over the course of the experiment revealed plateaus corresponding to the positive and negative phases of the square wave function (Fig. S1a).

Steady-state magnetic field values, $B_{0\_ss}$ were defined as the values measured three acquisitions before each transition. Linear fits to the positive and negative plateaus were used to estimate slow frequency drift, and the resulting drift estimate was subtracted from all acquisitions. The drift-corrected magnetic field values are shown in Fig. S1b. The average drift-corrected steady-state magnetic field was 19.47 nT for both positive and negative plateaus. Using Eq. (S-1), this field magnitude corresponds to a coil current of approximately 0.11 A.

The measured response did not follow the input waveform instantaneously. We therefore modeled each transition using the exponential function

| $B_{0}\left( t \right)=B_{0\_ss}\left( 1-e^{-t/\tau} \right)$ | , | Eq. (S-3) |
| --- | --- | --- |

where $t$ denotes the time elapsed since the transition and $\tau$ is the response time constant. Taking the logarithm of Eq. (S-3) yields

| $\log\left( 1-\frac{B_{0}\left( t \right)}{B_{0,\text{ss}}} \right)=-\frac{t}{\tau}$ | . | Eq. (S-4) |
| --- | --- | --- |

indicating that plots of $\log\left( 1-B_{0}/B_{0,\text{ss}} \right)$ versus $t$ are expected to be linear with slope of $-1/\tau$. The response time constants were therefore calculated as the negative inverse of the fitted slopes.

Fits were performed independently for each transition using nine consecutive acquisitions, with the final acquisition occurring sixteen acquisitions before the subsequent transition (red circles in Fig. S1b). Plots of $log\left( 1-B_{0}/B_{0\_ss} \right)$ as a function of $t$ exhibited an approximately linear relationship, supporting the use of a single-exponential model (Fig. S1c). The average time constant for transitions to positive magnetic field values was 1.10±0.03 s (mean ± SD), whereas transitions to negative magnetic field values yielded 1.03±0.02 s. The overall average time constant was therefore taken to be 1.06 s.

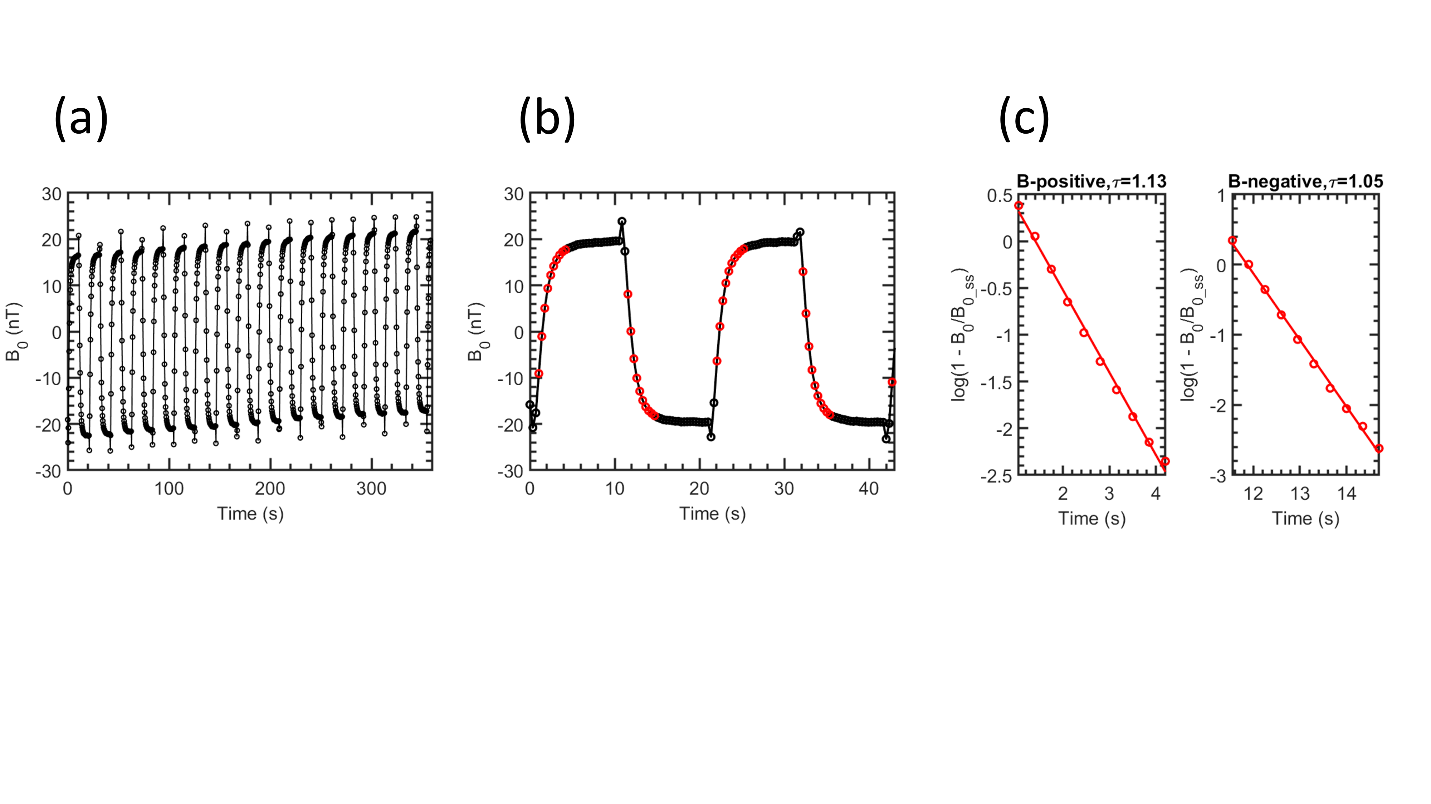

**Figure S-1 Characterization of the magnetic field generated by the solenoid. (a) Magnetic field values estimated from spectral-registration frequency measurements during application of a 0.048 Hz square-wave waveform. (b) Magnetic field values after correction for slow linear drift. Red circles indicate data points used for exponential fitting. (c) Log-transformed transition data and corresponding linear fits used to estimate the response time constant. The first plot shows the first transition to a positive magnetic field, the second shows the first transition to a negative magnetic field.**

The observed frequency-dependent attenuation is consistent with the general behavior expected from eddy-current responses in MRI systems. Previous studies have shown that time-varying magnetic fields induce multi-exponential eddy-current responses in conductive structures such as cryostat vessels and radiation shields, and that these responses are commonly modeled using one or more exponential decay constants.(2,3)

Small overshoots were observed following some square-wave transitions (Fig. S1a and Fig. S1b), indicating that the response was not perfectly described by a single exponential. The overshoots were substantially reduced when the solenoid was moved farther from the scanner bore while all drive electronics and solenoid hardware were otherwise unchanged. This observation suggests that at least part of the response may arise from interactions between the solenoid-generated magnetic field and conductive structures within the scanner environment. Consequently, the single-exponential model should be viewed as a description of the dominant response component rather than a complete characterization of the transfer function.

**Frequency response of the solenoid-scanner system**

We then characterized the frequency response of the system. This was done by performing additional scans on the phantom with the solenoid positioned adjacent to the scanner bore. The solenoid drive amplitude was 0.5 V, and sinusoidal waveforms were applied at frequencies of 0.05 Hz, 1 Hz, and 10 Hz.

The acquisition consisted of a PRESS pulse sequence with TR = 231 ms, TE = 33 ms, bandwidth = 5000 Hz, 544 complex points per echo, and a voxel size of 15 × 15 × 15 mm³. Data were acquired using a Siemens 20-channel head coil. No water suppression or frequency offset was applied, and 512 averages were collected.

Frequency and phase values were estimated from each acquisition using spectral registration (1). The resulting frequency estimates were converted to magnetic field values using the gyromagnetic ratio. For the 0.05 Hz and 1 Hz experiments, magnetic field amplitudes were obtained by fitting the drift-corrected magnetic field values to the model

| $B\left( t \right)=B_{\text{off}}+at+A\sin\left( 2\pi ft+\phi\right)$ |  | Eq. (S-5) |
| --- | --- | --- |

where $B_{\text{off}}$ is a constant offset, $a$ is a linear drift term, $A$ is the magnetic field amplitude, $f$ is the applied frequency, and $\phi$ is the phase offset.

Representative fits are shown in Fig. S2. The fitted magnetic field amplitudes were 18.0 nT at 0.05 Hz and 3.05 nT at 1 Hz. Thus, increasing the drive frequency by a factor of 20 reduced the measured magnetic field amplitude by a factor of 5.9.

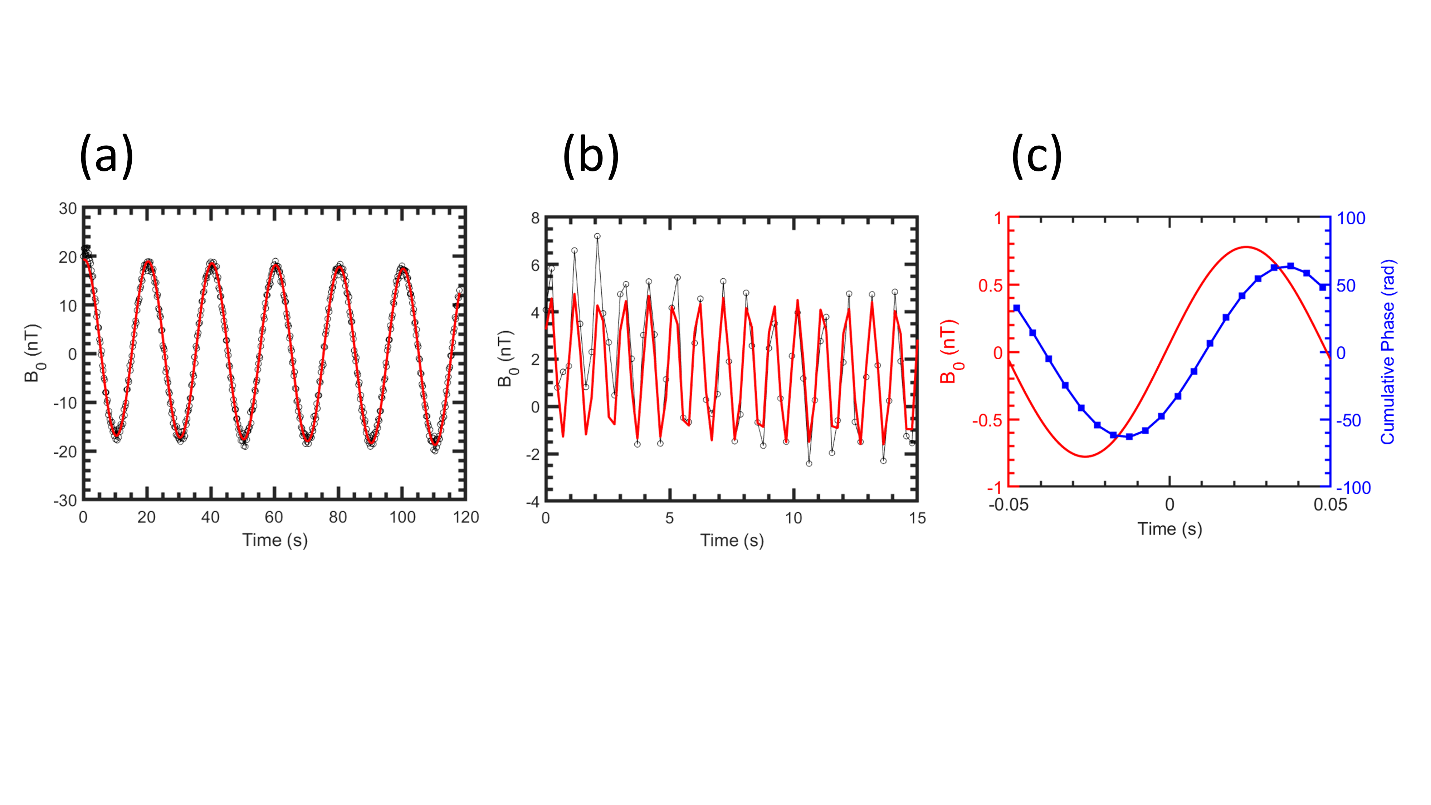

**Figure S-2 Sinusoidal magnetic field waveforms measured at (a) 0.05 Hz, (b) 1 Hz, and (c) 10 Hz. In (a) and (b), waveforms were recovered by calculating one frequency value per TR, shown by black circles, using spectral registration. The red solid lines show a sinusoidal fit to the data. In (c), the magnetic field waveform, shown by the red solid line, was obtained using MR-MFTR. This magnetic field waveform was calculated from the cumulative phase waveform shown by the blue squares and fit with the blue line.**

The attenuation observed between 0.05 Hz and 1 Hz was compared with the time constant measured from the square-wave experiments. Assuming a first-order response with time constant $\tau=1.06 \text{s}$, the frequency response is

| $\left\vert H\left( f \right) \right\vert=\frac{1}{\sqrt{1+\left( 2\pi f\tau\right)^{2}}}$ | . | Eq. (S-6) |
| --- | --- | --- |

Using the measured amplitude at 0.05 Hz (18.0 nT) as a reference, this model predicts an amplitude at 1 Hz of

| $A_{1\text{Hz}}=18.0\frac{\left\vert H\left( 1 \right) \right\vert}{\left\vert H\left( 0.05 \right) \right\vert}=2.8 \text{nT}$ | . | Eq. (S-7) |
| --- | --- | --- |

This value is in good agreement with the experimentally measured amplitude of 3.05 nT.

The same model predicts an amplitude at 10 Hz of

| $A_{10\text{Hz}}=18.0\frac{\left\vert H\left( 10 \right) \right\vert}{\left\vert H\left( 0.05 \right) \right\vert}=0.30\sim\text{nT}$ | . | Eq. (S-8) |
| --- | --- | --- |

We used MR-MFTR to recover the magnetic field waveform at 10 Hz. This was done using $t_{max}$= 0.08 s, where SNR was maximized, and the same postprocessing parameters as used to analyze the MR-MFTR data in the main text ($t_{fit}$ = 0.01 s, $N_{drift}$ = 7, and $N_{smooth}$ = 160). The magnetic field amplitude was found to be 0.78 nT. Thus the measured 10 Hz response exceeded the prediction of the simple first-order model by a factor of approximately 2.6.

The agreement between the measured and predicted amplitudes at 1 Hz indicates that the dominant attenuation mechanism is well described by the experimentally measured time constant of approximately 1 s. However, the larger-than-predicted response at 10 Hz suggests that the system cannot be fully described by a single exponential decay. Additional response components with shorter time constants may contribute at higher frequencies, resulting in weaker attenuation than predicted by the simple first-order model.
